# Reversal of collagen oxidation elicits anti-fibrotic activity in models of human lung fibrosis

**DOI:** 10.64898/2026.12.08.772236

**Authors:** Hend Abdelhamid, Megan Tarte, Maurice Newton, Reem Aboushousha, Juliana Barbosa Torreao Dau, Elizabeth M. Corteselli, Maximilian MacPherson, Shi B. Chia, Thomas Baron, Daniel Bernier, Margaret Haley, Kelly J. Butnor, James S. Hagood, Victor J. Thannickal, Steven K. Huang, Grant W. Hennig, Douglas J. Taatjes, Albert van der Vliet, Vikas Anathy, Yvonne M.W. Janssen-Heininger

## Abstract

Idiopathic pulmonary fibrosis is characterized by excessive, disordered extracellular matrix that drives disease progression. We recently identified glutathione modification of collagen 1 in idiopathic pulmonary fibrosis, along with decreased activity of glutaredoxin, the enzyme that reduces protein glutathionylation. Herein, we addressed how glutathione modification affects collagen 1 biophysical properties and investigated the impact of glutaredoxin on collagen 1 turnover, fibroblast activation, and fibrosis in human lungs. We showed that glutathione modification substantially disrupts collagen 1 organization and biophysical properties and activates integrin B1 and myocardin-related transcription factor A-linked mechanosensing pathways in fibroblasts from idiopathic pulmonary fibrosis patients. In lung tissues or precision-cut lung slices from idiopathic pulmonary fibrosis patients, glutaredoxin augmented collagenase degradability of collagen 1, decreased collagen 1 content, and indices of fibroblast activation. The glutathione precursor, N-acetyl cysteine, failed to induce protein de-glutathionylation and had substantially lower activity than glutaredoxin towards limiting fibroblast activation. In contrast, simultaneous treatment of fibrosis-derived fibroblasts or precision-cut lung slices with glutaredoxin and FDA-approved pirfenidone showed cooperative anti-fibrotic actions. These findings indicate that collagen glutathione modification contributes to collagenase resistance and fibroblast mechanotransduction. Glutaredoxin’s impact on collagen proteostasis may represent a potential therapeutic strategy for normalizing extracellular matrix mechanics and attenuating idiopathic pulmonary fibrosis.

## INTRODUCTION

Idiopathic Pulmonary Fibrosis (IPF) is an aging-associated disease with limited treatment options and a median survival of only 3-5 years (1, 2). Pirfenidone and Nintedanib are well-established FDA-approved drugs used in the management of IPF (3), and although these slow the rate of lung function decline, they do not reverse the established fibrotic remodelling and offer minimal impact on overall survival. Recently approved Nerandomilast also slows lung function decline (4), although the long-term impact remains to be revealed. IPF is accompanied by increases in extracellular matrix (ECM) deposition, which is disorganized and displays increased stiffness, leading to cellular activation (5). The IPF ECM transmits aberrant signals through integrins. Subsequent activation of mechanosensing pathways augments transcription of ECM components and crosslinking enzymes, creating a feedforward loop that sustains myofibroblast activation and drives disease progression (6). Key contributing processes that lead to increased rigidity of ECM in IPF are oxidative pathways that induce various post-translational modifications and cross-linking events (7).

Glutathione (GSH) is a critical controller of the cellular oxidative environment. Changes in GSH homeostasis have been reported in IPF lungs (8–10). Despite these observations, clinical trials aimed at augmenting GSH levels in IPF, using the non-specific thiol molecule and GSH precursor, N-acetylcysteine (NAC), largely failed to demonstrate therapeutic benefit (11, 12). These disparate observations highlight the need for improved understanding of the biochemical events affected by GSH disruptions to yield effective pharmacologically-actionable and disease-modifying approaches to reset oxidative homeostasis.

GSH can directly control protein oxidation states via its covalent attachment to protein cysteines, a process known as protein glutathionylation (PSSG) (13, 14). Glutaredoxin (GLRX) is a highly potent enzyme that reverses PSSG. We have shown that glutathione-modified proteins are increased in the lungs of IPF patients and inversely correlate with lung function. We furthermore revealed that GLRX activity was diminished in IPF lungs and that augmentation of GLRX reversed lung fibrosis in mice (15). Interestingly, GLRX (16) and pirfenidone (17) also elicit antifibrotic activity in the liver, where pirfenidone’s anti-fibrotic activity depends on GLRX (17). Collectively, these findings highlight the therapeutic relevance of targeting dysregulated glutathione-mediated protein oxidation events in pulmonary fibrosis, and the potential to enhance the efficacy of existing anti-fibrotic treatments.

The proteins that are targets for glutathione modification in the IPF lungs remain unknown except for a few proteins we previously identified, including GLRX itself and, importantly, collagen 1 (COL1-SSG) (15, 18). We showed that glutathione modification of COL1 *in vitro* promotes resistance to collagenase degradation and fibroblast activation (18). These observations prompted us to examine the biophysical properties of COL1-SSG and the role of GLRX in reversing COL1-SSG in IPF tissue and lung fibroblasts. We also directly compared the relative potencies of GLRX and NAC in protein deglutathionylation and assessed whether GLRX cooperates with pirfenidone to elicit anti-fibrotic responses. Our collective findings demonstrate that COL1-SSG affects its biophysical properties, contributes to collagenase resistance and fibroblast mechano-transduction. Our results showing that glutaredoxin reverses COL1-SSG, attenuates IPF fibroblast activation, COL1 deposition in IPF-derived precision-cut lung slices and cooperates with pirfenidone point to a potential therapeutic strategy towards normalization of extracellular matrix disruptions in idiopathic pulmonary fibrosis.

## RESULTS

### Glutathione-modification of COL1 (COL1-SSG) alters biophysical properties and fibril architecture

We previously demonstrated that COL1 is a target for glutathione modification (COL1-SSG) in IPF lung tissues, compared with non-diseased human lungs, and COL1-SSG resists collagenase degradation (18). However, it remains unknown how glutathione modification modifies the biophysical properties of COL1. Assessment of turbidity kinetics revealed that COL1-SSG exhibited a markedly shortened lag phase and a higher plateau compared to COL1 gels. (Fig. 1A), consistent with increased fibril mass and bundle thickness (19–21). COL1-SSG also exhibited a higher initial absorbance, indicative of light scattering from pre-formed aggregates. We next used Second Harmonic Imaging Microscopy (SHIM) to visualize the collagen network assembly after gelation. COL1 gels exhibited a fine, uniformly distributed fibrillar mesh, consistent with native collagen self-assembly (22). In contrast, COL1-SSG gels formed thick and coarse fibril bundles with a highly interconnected network that forms focal clusters not observed in native COL1 (Fig. 1B,C). To quantify these differences, collagen fibers were isolated from the background in each z-stack using a uniform intensity threshold and particle filter (Fig. E1A). The overall density of extracted collagen fibers was 6-fold higher in COL1-SSG compared to unmodified COL1 across 9 replicas from 3 independent experiments (Fig. 1D). Discrete density analysis further showed that COL1-SSG gels contained dense collagen clusters distributed throughout the gel stack (Supplement movie 1). Clusters in which fibers occupied more than 10% of the 20 µm radial search area were largely absent in COL1 gels but occupied ∼1/4 of the total filament area in COL1-SSG gel stacks and were 7.8-fold higher in COL1-SSG (Fig. 1E–G, E1B). Consistent with these structural differences, COL1-SSG gels were visibly more opaque than COL1 gels (Fig. E1C). Taken together, these data indicate that glutathione modification of COL1 alters its fibril assembly kinetics and overall network architecture, resulting in an altered, heterogeneous ECM. These findings point to glutathionylation as an oxidative collagen modification that affects COL1 biophysical properties.

**Fig. 1:**
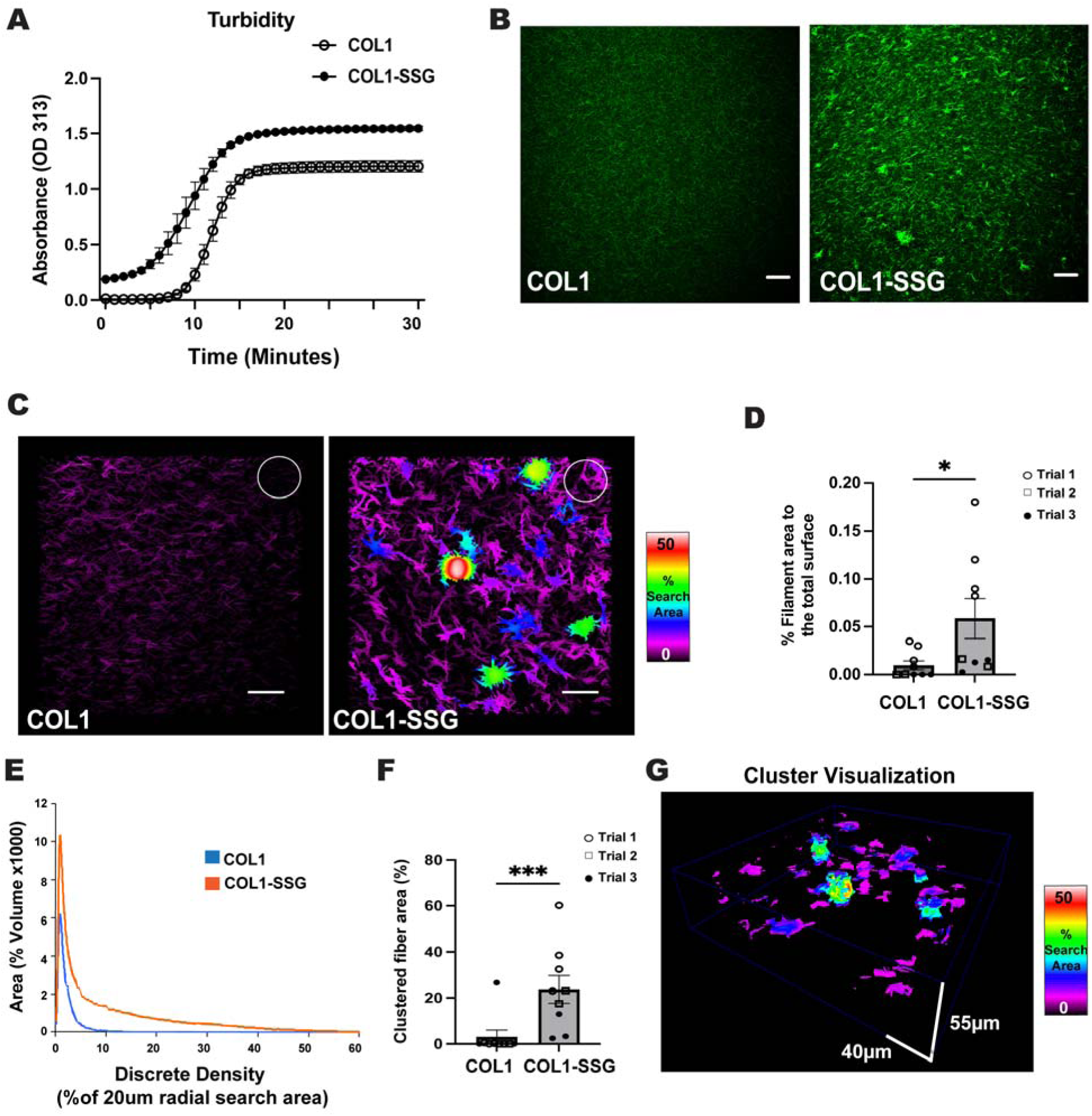
Impact of glutathione modification on COL1 biophysical properties and fibril architecture. **A)** Turbidity kinetics for rat tail COL1 and COL1-SSG. Absorbance was measured at 313 nm at 37°C over 30 minutes. **B)** Second harmonic image microscopy (SHIM) images of COL1 and COL1-SSG gels 24 hours after polymerization. Scale bar = 50µm. **C)** Example of discrete density maps from COL1 and COL1-SSG gels. Scale bar = 40µm. Each fiber coordinate is color-coded by the percentage of its 20 µm radial search area (insert circle) occupied by other above-threshold fibers (0–50+%). **D)** Quantification of the density of collagen fibers above the 25K intensity threshold, expressed as the percentage of the image stack (n = 9) gels per group from 3 independent experiments. **E)** Discrete density histograms for COL1 and COL1-SSG gels, shown as the area occupied at each density (% of stack volume × 1000). Curves represent the mean of n = 9 gels per group. **F)** Clustered fiber area, expressed as the percentage of total filament area with a discrete density value greater than 10% (within a 20 µm radial search area), in COL1 and COL1-SSG gels. Each symbol represents one gel; symbol shapes indicate independent experiments (Trials 1–3). **G)** Three-dimensional visualization of discrete density clusters throughout the COL1-SSG from one of the representative gels within the z-stack. D and F) Data are mean ± SEM; n = 9 gels per group from 3 independent experiments; Statistical significance was determined by the Mann-Whitney test. *p < 0.05, ***p < 0.001.

### Collagen glutathionylation drives fibroblast activation via integrin-dependent matrix mechanosensing

We previously showed that COL1-SSG elicits activation of mechanosensing pathways in normal human lung fibroblasts (NHLF) (18). However, the implication of COL1-SSG for IPF lung fibroblasts (IPF-LF) or IPF lung tissues remains unclear. COL1-SSG and total COL1 were increased in cell lysates as well as conditioned medium from IPF-LF compared to NHLF (Fig. 2A). Focal adhesion kinase (FAK) and SRC are activated by phosphorylation in response to integrin clustering (23). Increases in COL1-SSG in IPF-LF compared to NHLF observed herein coincided with increases in pFAK and p-SRC (Fig. 2B and E2A). Changes in the spatial arrangement of collagen fibrils provide local mechanical cues that activate mechano-sensing pathways via integrins (24). We therefore assessed whether COL1-SSG elicits integrin activation. Increased co-localization of Integrin α11 (ITGA11) with activated B1 (ITGB1) subunits was apparent in IPF-LF seeded on COL1-SSG compared to native COL1 (Fig. 2C). IPF-LF plated on COL1-SSG showed enhanced MRTF-A nuclear translocation, compared to cells plated on COL1, wherein MRTF-A remained cytosolic (Fig. 2D). In IPF-LF, COL1-SSG increased in Collagen Triple Helix Repeat Containing 1 (CTHRC1), a marker of fibrotic fibroblasts, which was not detectable in IPF-LF plated on COL1. The COL1-SSG-mediated increases in CTHRC1 immunoreactivity were completely abolished when nuclear translocation of MRTF-A was blocked using CCG-1423 (25) (Fig. 2E and E2B). Next, we tested whether COL1-SSG induced similar responses in NHLF. NHLF seeded onto COL1-SSG-coated glass slides showed increased ITGB1 immunoreactivity 24 hours later. Increases in ITGA11 immunoreactivity or increases in MRTF-A nuclear translocation were not observed at the same time point (Fig. E2C and E2D). However, 72 hours post-plating of NHLF on COL1-SSG, significant increases in ITGA11 immunoreactivity and MRTF-A nuclear translocation were observed compared to cells plated on COL1 (Fig. E2E and E2F). Overall, these data show that glutathione modification of COL1A1 activates a mechanosensing pathway linked to the integrin B1 subunit and results in a pro-fibrotic phenotype in IPF and normal fibroblasts.

**Fig. 2:**
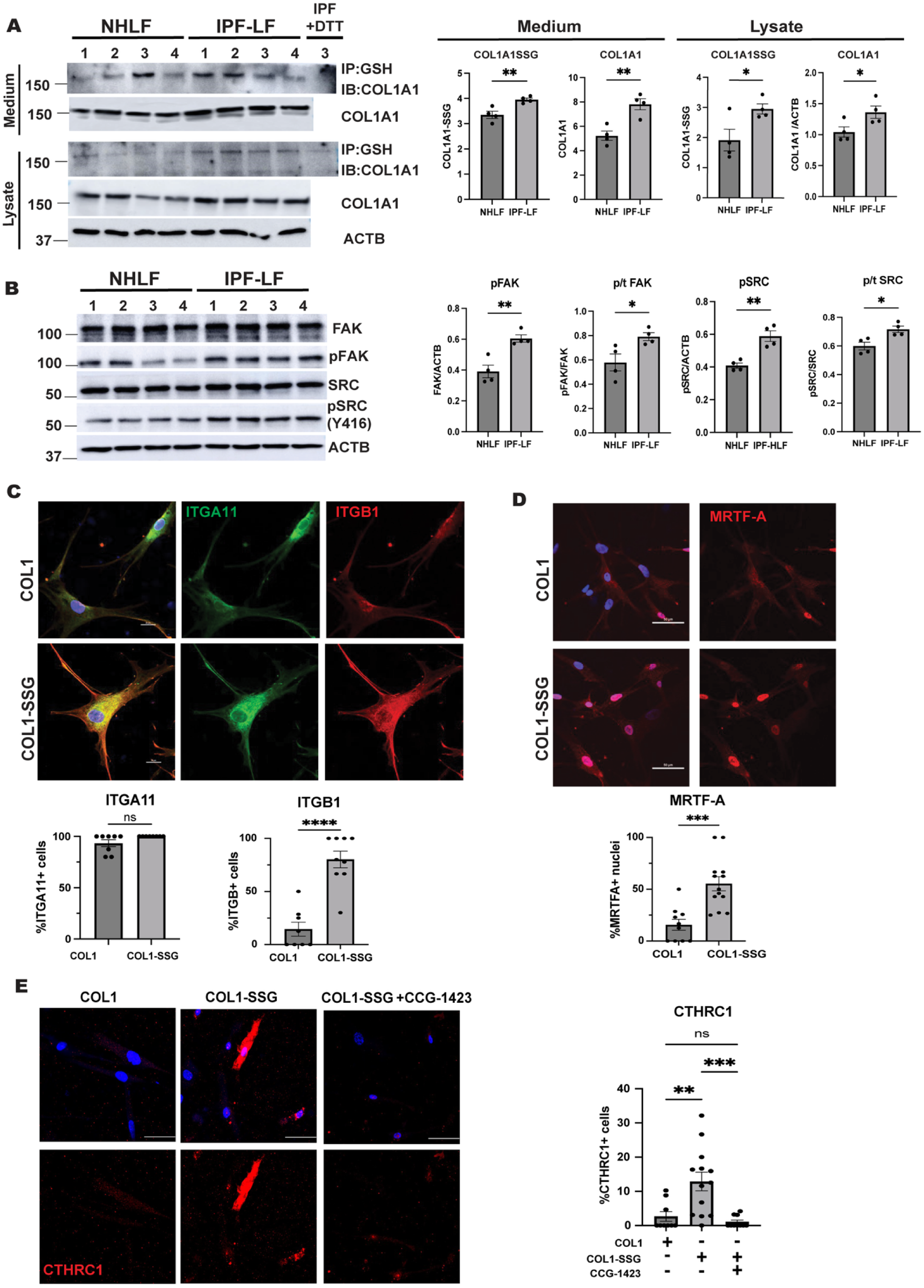
Increases in COL1-SSG in idiopathic pulmonary fibrosis lung fibroblasts are associated with fibroblast activation. **A)** Analysis of COL1A1 S-glutathionylation (COL1A1-SSG) in cultured fibroblasts from non-diseased lungs (NHLF) or IPF-derived fibroblasts (IPF-LF). Top: COL1A1 and COL1A1-SSG in the conditioned medium. Bottom: COL1A1 and COL1A1-SSG in the cell lysate. +DTT reagent control to reduce glutathione-modified proteins prior to IP. ACTB: loading control. **B)** Western blot assessment of p-SRC (Y416), SRC, pFAK and FAK in NHLF and IPF-LF. ACTB: loading control. **A and B:** Each numbered lane represents a tissue sample of an individual fibroblast line. Right: quantification of Western blots using ImageJ software. Blots from cell lysates were normalized to ACTB. **C)** Representative images of ITGA11 and ITGB1 immunostaining of IPF-LF plated on rat tail COL1 versus COL-SSG (n=3). **D)** MRTF-A immunostaining of IPF-LF plated on COL1 versus COL-SSG (n=3). **E)** CTHRC1 immunostaining of IPF-LF plated on COL1-SSG and treated with 5 uM MRTF-A inhibitor (CCG-1423) for 24 hours. At least 3 images per condition/cell line were quantified. Scale bar = 50 μm. \**P*<0.05, \*\**P*<0.005, \*\*\**P*<0.0005, \*\*\*\**P*<0.0001. Student’s t-test was used for all panels except E, which was analyzed by one-way ANOVA with Tukey’s multiple comparisons test. Graphs are represented as mean ± SEM. Raw images were used for quantification with HALO software. Images were linearly scaled (LUT) across all groups; no gamma adjustments were applied. No pseudo-coloring was used.

### GLRX increases collagen degradability in IPF tissues

As stated before, glutathione-modified COL1 is more resistant to collagenase-mediated degradation compared to unmodified COL1 (18). We next tested whether GLRX can directly reduce glutathionylated COL1 and restore its susceptibility to collagenase-mediated degradation. We first glutathionylated COL1 with biotin-GSH in the presence of glucose/glucose oxidase (Glc/GOx) to generate a low flux of hydrogen peroxide (H₂O₂) (26). Streptavidin reactivity confirmed the COL1-SSG formation. After removal of excess biotin-GSH, incubation with recombinant GLRX and its reducing system reversed the streptavidin reactivity (Fig. 3A). Using an orthogonal approach, we labelled COL1 with di-eosin glutathione disulfide (diE-GSSG), a self-quenching fluorescent reagent that glutathionylates protein thiols while remaining quenched. COL1-E-SSG was subjected to recombinant GLRX, for assessment of release of fluorescent Eosin-GSH from COL1 (Fig. 3B). As expected, reaction with GLRX produced a linear increase in eosin fluorescence, representing the release of fluorescent GSH-eosin (E-GSH) upon deglutathionylation of COL1, whereas no changes in fluorescence were observed with COL1-E-SSG, COL1 or COL1 + GLRX (Fig. 3C). We next explored whether GLRX-mediated glutathione removal augments collagenase-mediated degradation of COL1. COL1 and COL1-SSG were pretreated with GLRX and then incubated with bacterial collagenase I at 37 °C for 24 hours. Consistent with our prior data, COL1-SSG resulted in resistance to collagenase degradation (18) (Fig. 3D). Pre-treatment with GLRX overcame the resistance of COL1-SSG to collagenase-mediated degradation (Fig. 3D). Given that GLRX can recognize and reduce COL1-SSG and that GLRX activity is decreased in IPF lungs, we next explored whether incubation of IPF tissues with GLRX augments collagenase-mediated degradation of COL1A1. We homogenized crude IPF lung tissue extracts in a Tris-containing buffer, and the resultant supernatants were incubated with enzymatically active GLRX for 2 hours, followed by incubation with collagenase 1 (Fig. 3E). Incubation of lung homogenates with GLRX led to improved collagenase-mediated degradation of COL1A1 compared to the lysates treated with collagenase alone (Fig. 3F). Overall, these findings identify COL1-SSG as a bona fide substrate for GLRX-mediated deglutathionylation and suggest that COL1 accumulation in IPF lungs may be linked to its glutathione modification and subsequent collagenase resistance.

**Fig. 3:**
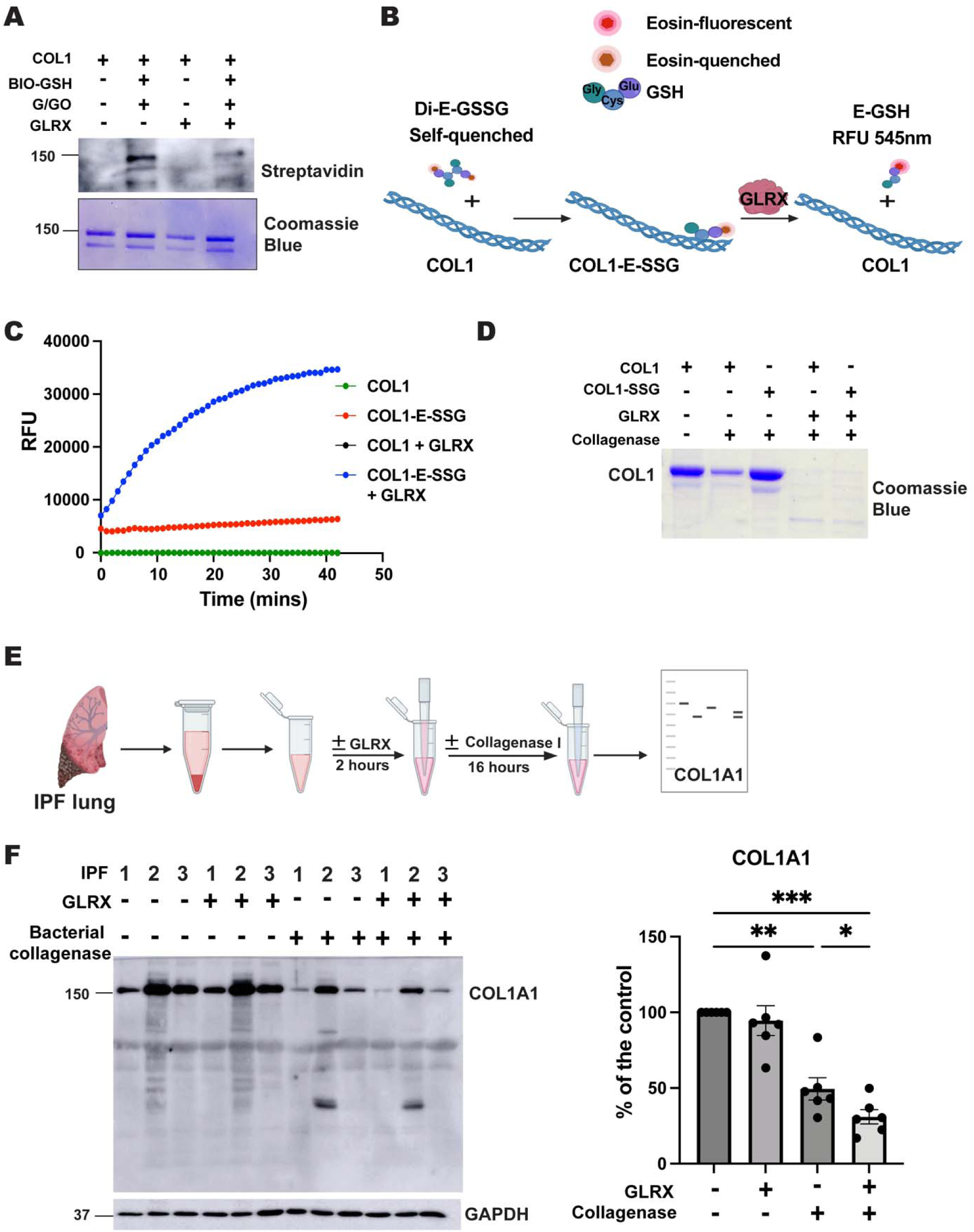
Glutaredoxin deglutathionylates human type I collagen and increases collagen degradability in IPF tissues. **A)** Upper panel: Glutathionylation of human COL1 with GSH-Biotin and detection via streptavidin Western blotting and impact of GLRX. Lower panel: Collagen loading assessed using a Coomassie Blue stain. G/GO: Glucose + glucose oxidase used to generate H_2_O_2_. **B)** Schematic of the glutathionylation reaction of COL1 with di-E-SSG (fluorescence quenched) and deglutathionylation of COL1-SSG by GLRX, leading to increased fluorescence of E-GSH detected at 545 nm. **C)** Fluorescence (RFU) of E-GSH recorded over 40 minutes in COL1 or COL1-E-SSG in the presence or absence of GLRX. Excitation 525nm, emission 545 nm. Data are representative of 3 independent experiments. **D)** Assessment of collagenase-mediated degradation of COL1 or COL1-SSG and impact of GLRX. COL1 or COL1-SSG were incubated with recombinant GLRX (35 µg/ml) at 37°C for 2 hours, prior to incubation with collagenase for an additional 12-16 hours. **E)** Layout of the experimental design. **F)** Western blot assessment of COL1A1 after sequential GLRX and collagenase treatment. Each numbered lane represents a tissue sample of an individual human subject. Blots are representative of 6 IPF lungs. Quantification of the ∼ 150 kDa COL1A1 band was performed using ImageJ software. GAPDH served as a loading control. Illustrations were made in BioRender. \**P*<0.05, \*\**P*<0.005 and \*\*\**P*<0.0005 (One-way ANOVA with Tukey’s multiple comparisons test). Graph represents mean ± SEM values.

### Recombinant GLRX decreases COL1-glutathione modification and COL1 secretion and attenuates activation of human lung fibroblasts (HLF)

We previously showed that administration of GLRX into the airways of mice with bleomycin or transforming growth factor beta 1 (TGFB1)-induced fibrosis reversed some of the existing collagen accumulation (15). However, it remains unknown whether GLRX affects fibroblast biology. We therefore assessed the impact of recombinant GLRX on fibroblast activation and ECM secretion. HLF from non-diseased lungs were treated with recombinant GLRX before stimulation with TGFB1. Remarkably, GLRX not only decreased COL1-SSG secretion but also led to marked reductions in total COL1A in cell lysates and conditioned media (Fig. 4A). In addition, GLRX dampened TGFB1-stimulated ACTA2 expression. GLRX also attenuated the TGFB1-mediated increases in nuclear MRTF-A and ITGB1 immunoreactivity to levels comparable with untreated NHLFs (Fig. 4B). ITGB1 binds to specific motifs within fibrillar collagens, notably the GFOGER (Gly-Phe-Hyp-Gly-Glu-Arg) sequence located in the triple-helical domain and mediates cell-dependent adhesion to collagen I (27). We next examined whether the GFOGER peptide overcomes the ability of GLRX to suppress TGFB1-induced activation of ITGB1, nuclear MRTF-A, and COL1A1 secretion. In this shortened treatment regimen, GLRX led to slight decreases in COL1 in conditioned medium of TGFB1-stimulated cells. Administration of the GFOGER peptide reversed these decreases (Fig. 4C). Additionally, treatment with the GFOGER peptide overcame the ability of GLRX to diminish activation of ITGB1 and nuclear MRTF-A in TGFB1-stimulated cells (Fig. 4D). Lastly, in IFP-LF, we showed that GLRX substantially decreased overall COL1A1 and COL1-SSG (Fig. 4E). In aggregate, these results show that recombinant GLRX potently dampens TGFB1-mediated HLF activation, in association with decreases in COL1A1 and COL1-SSG and decreased integrin β1-linked MRTF-A signalling.

**Fig. 4:**
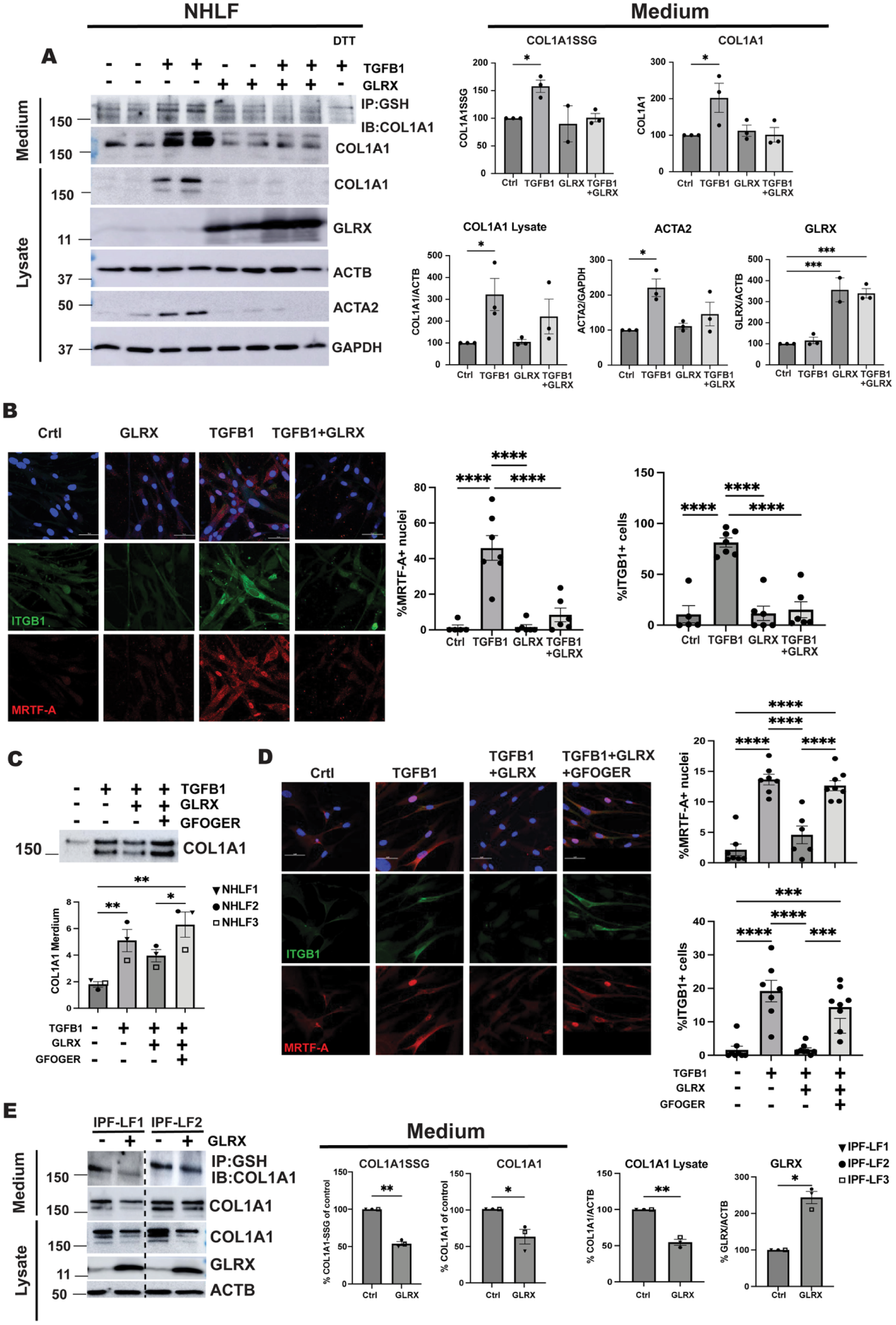
GLRX decreases activation of human lung fibroblasts and attenuates COL1 secretion and COL1-glutathione modification. **A)** Western blot analysis of COL1A1, COL1A1-SSG, ACTA2 and GLRX in lysates and conditioned medium of normal human lung fibroblasts exposed to TGFB1 (0.5 ng/ml) for 48 hrs. ACTB, GAPDH: loading controls. Duplicate lanes are technical replicates. Right: quantification of Western blots from 3 representative experiments. Blots from cell lysates were normalized to ACTB or GAPDH. **B)** Representative images of ITGB1 and MRTF-A immunostaining of normal human lung fibroblasts plated on unmodified RTCOL1**. A and B:** Cells were plated in the presence of 20 μg/ml GLRX or vehicle, prior to TGFB1 (0-0.5 ng/ml) for 48 hr. Right: quantification of % nuclear MRTFA^+^ cells (left) and % cells expressing activated ITGB1 (right). **C, D)** Impact of GFOGER peptide on COL1A1 (C) or ITGB1 and MRTF-A immunostaining (D). Cells were incubated with GLRX (20 μg/ml) at the time of plating, followed by treatment with TGFB1 (0.5 ng/ml). 24 hrs post TGFB1, cells were switched to serum-free DMEM/F12 medium for 24 hrs prior to incubation with GFOGER peptide (10 μg/ml) for an additional 24 hrs. **C)** Western blot analysis of COL1A1 in conditioned medium. Bottom: quantification of Western blots. N=3 biological replicates. **D)** Representative images of ITGB1 and MRTF-A immunostaining Right: quantification of % nuclear MRTFA^+^ cells (top) and % cells expressing ITGB1 (bottom) (n=3). **E)** Impact of recombinant GLRX on COL1A1 and COL1A1-SSG in lysates and conditioned media of IPF-LF detected via Western blotting (n=3) GLRX 20 μg/ml was added at the time of IFP-LF plating and present for 5 days. Right: Quantification of Western Blots. Blots from cell lysates were normalized to ACTB. Quantification of blots was performed using ImageJ software. B and D: Scale bar = 50μm. At least 3 images per condition/patient were quantified. \**P*<0.05, \*\**P*<0.005, \*\*\**P*<0.0005, \*\*\*\**P*<0.0001 (One-way ANOVA with Tukey’s multiple comparisons test for panels A-D while Student’s t-test in Panel E). Graphs are represented as mean ± SEM. Raw images were used for quantification with HALO software. Images were linearly scaled (LUT) across all groups; no gamma adjustments were applied. No pseudo-coloring was used.

### Comparative evaluation of NAC and GLRX reveals only activity of GLRX towards the reversal of protein-glutathione modification

Prior reports demonstrating that NAC does not elicit robust therapeutic benefit in IPF lower the incentive towards redox-based therapeutics aimed at normalizing GSH redox homeostasis (11, 12). As stated earlier, NAC is a small thiol and a GSH precursor (Fig. 5A). The extent to which NAC has activity as a deglutathionylating agent and how this compares to GLRX’s activity remains unknown. We therefore directly compared NAC and GLRX for their relative potencies as deglutathionylating agents and their ability to dampen COL1A1 secretion and COL1-glutathione modification in response to TGFB1. We used Eosin-tagged-glutathione-modified bovine serum albumin as a model protein (28) and incubated this with equimolar concentrations of GLRX or NAC. Results in Fig. 5B show no detectable activity of NAC towards the removal of GSH from albumin, in contrast to the robust activity of GLRX as a de-glutathionylating agent. Increasing the NAC concentration to 5 mM also failed to augment deglutathionylating activity, and longer incubation times with NAC also did not demonstrate de-glutathionylating activity (not shown). Furthermore, while treatment of NHLF with GLRX led to decreases in TGFB1-induced intracellular and secreted COL1A1 and decreased COL1-SSG, equimolar amounts of NAC failed to significantly attenuate the content of these proteins (Fig. 5C). GLRX also showed increased potency over NAC in lowering TGFB1-induced POSTN, a marker of fibroblast activation (Fig. 5C). Concentrations of NAC in the mM range were required to decrease TGFB1-stimulated POSTN, and COL1 compared to μM amounts of GLRX. Overall, these observations demonstrate that NAC has no substantial deglutathionylating activity compared to the potent activity of GLRX, and that GLRX has substantially increased potency over NAC in attenuating fibroblast activation. These collective findings highlight a unique biochemical mode of action of GLRX which differs from NAC.

**Fig. 5:**
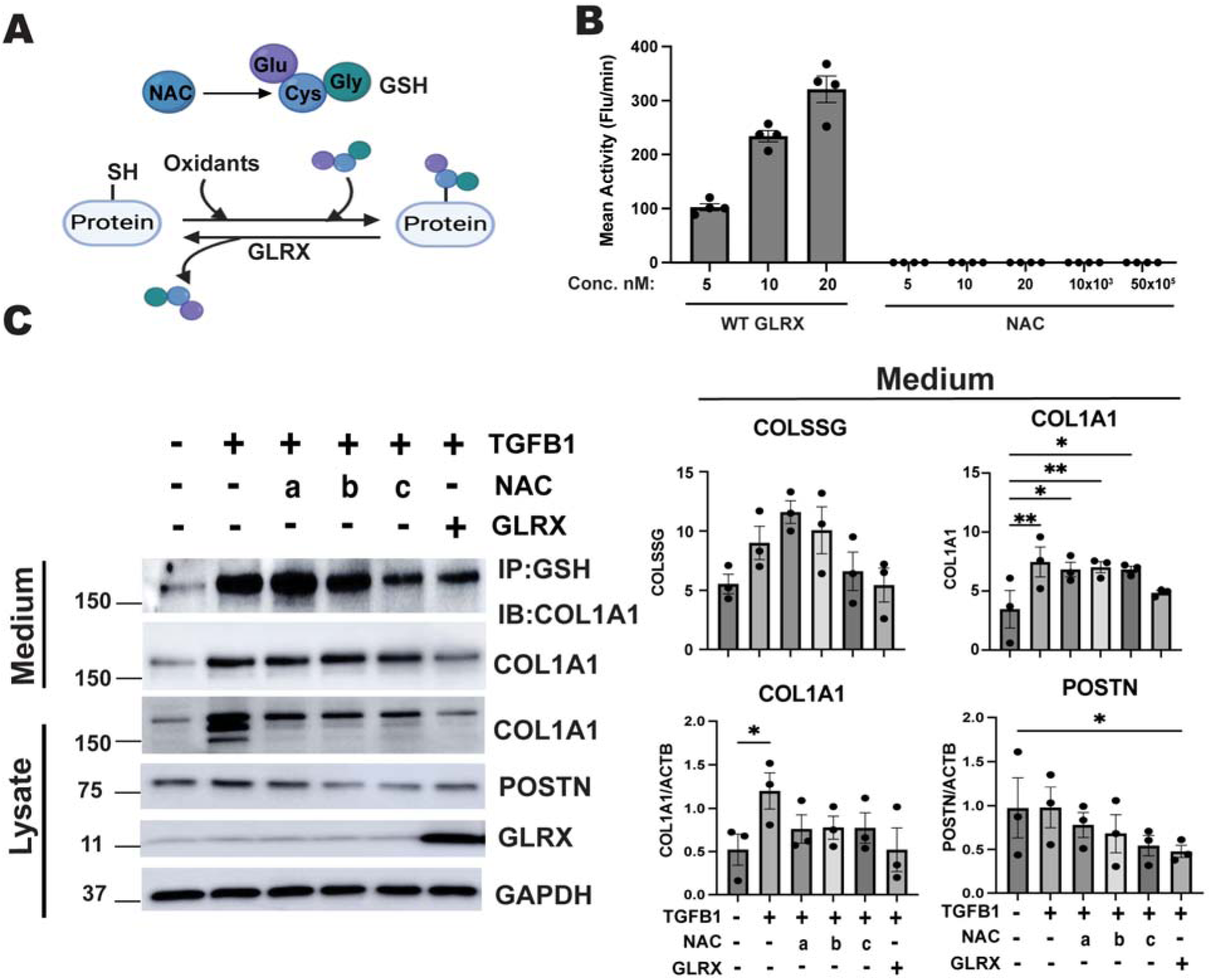
Glutaredoxin, but not N-acetylcysteine (NAC), reverses protein-glutathione modification. **A)** A diagrammatic illustration of N-acetylcysteine as a GSH precursor. Also shown is the action of GLRX as a catalyst of de-glutathionylation. **B)** Comparative assessment of deglutathionylation activity of recombinant GLRX and NAC using diE-GS-BSA as a substrate (n=3). **C)** Comparative effect of equivalent concentrations of GLRX and NAC on COL1A1, COL1A1-SSG and POSTN. Normal human lung fibroblasts were exposed to GLRX (17.5μg/ml = 1 μM) or NAC (a= 2 μM, b= 10 μM or c= 1000 μM) for 24 hrs prior to stimulation with 0.5 ng/ml TGFB1 for 48 hours. Right: Quantification of Western Blots. Blots from cell lysates were normalized to ACTB (n=3 experiments) using ImageJ software. Illustrations were made in BioRender. *P<0.05 and \*\**P*<0.005 (One-way ANOVA with Tukey’s multiple comparisons test).

### The anti-fibrotic activity of pirfenidone in lung fibroblasts is controlled by GLRX

A previous study demonstrated that pirfenidone (PFD) protects against liver fibrosis and that its anti-fibrotic action depends on GLRX (17). We therefore addressed whether in IPF lung fibroblasts a similar cooperativity between GLRX and PFD exists. Simultaneous treatment of IPF-LF with GLRX plus PFD resulted in profound decreases in glutathione-modified COL1 and total COL1A1, compared to cells treated with GLRX or PFD alone (Fig. 6A). GLRX plus PFD also led to robust decreases in POSTN in IPF-LF, compared to either agent alone (Fig. 6A). While PFD alone did not result in detectable increases in GLRX, concomitant incubation of GLRX plus PFD led to increases in GLRX content, compared to incubation with GLRX alone (Fig. 6A, Fig. E3A). To further investigate the pathways affected by GLRX and/or PFD, we conducted bulk RNA sequencing on five independent IPF-derived fibroblast lines treated with PFD or GLRX alone, or their combination. Bulk RNA sequencing analysis showed that PFD modulated 88 genes in IPF-LF, while GLRX plus PFD affected the expression of 68 genes compared to the control group (Fig. 6B and 6C). Treatment with GLRX alone did not result in statistically significant differences in gene expression (not shown). In IPF-LF treated with GLRX plus PFD, 35 of the differentially expressed genes (DEGs) were unique compared to the PFD treatment alone (Fig. 6B). Notably, Gene Ontology Biological Process (GOBP) enrichment analysis of genes uniquely affected in the PFD plus GLRX group revealed gene sets in “response to oxygen-containing compound”, “response to lipid” and “homeostatic process” classes (Table S1, Fig. 6D), some of which have been shown to contribute to fibroblast activation (29–32). *GLRX* mRNA levels were unchanged across all treatment conditions (Fig. E3B), indicating that the increases in intracellular GLRX protein in PFD+GLRX-treated cells reflect enhanced uptake of exogenous GLRX rather than induction of *GLRX*. Altogether, these findings suggest that GLRX promotes PFD’s anti-fibrotic action in lung fibroblasts and demonstrate cooperativity between GLRX and PFD in their anti-fibrotic actions.

**Fig. 6:**
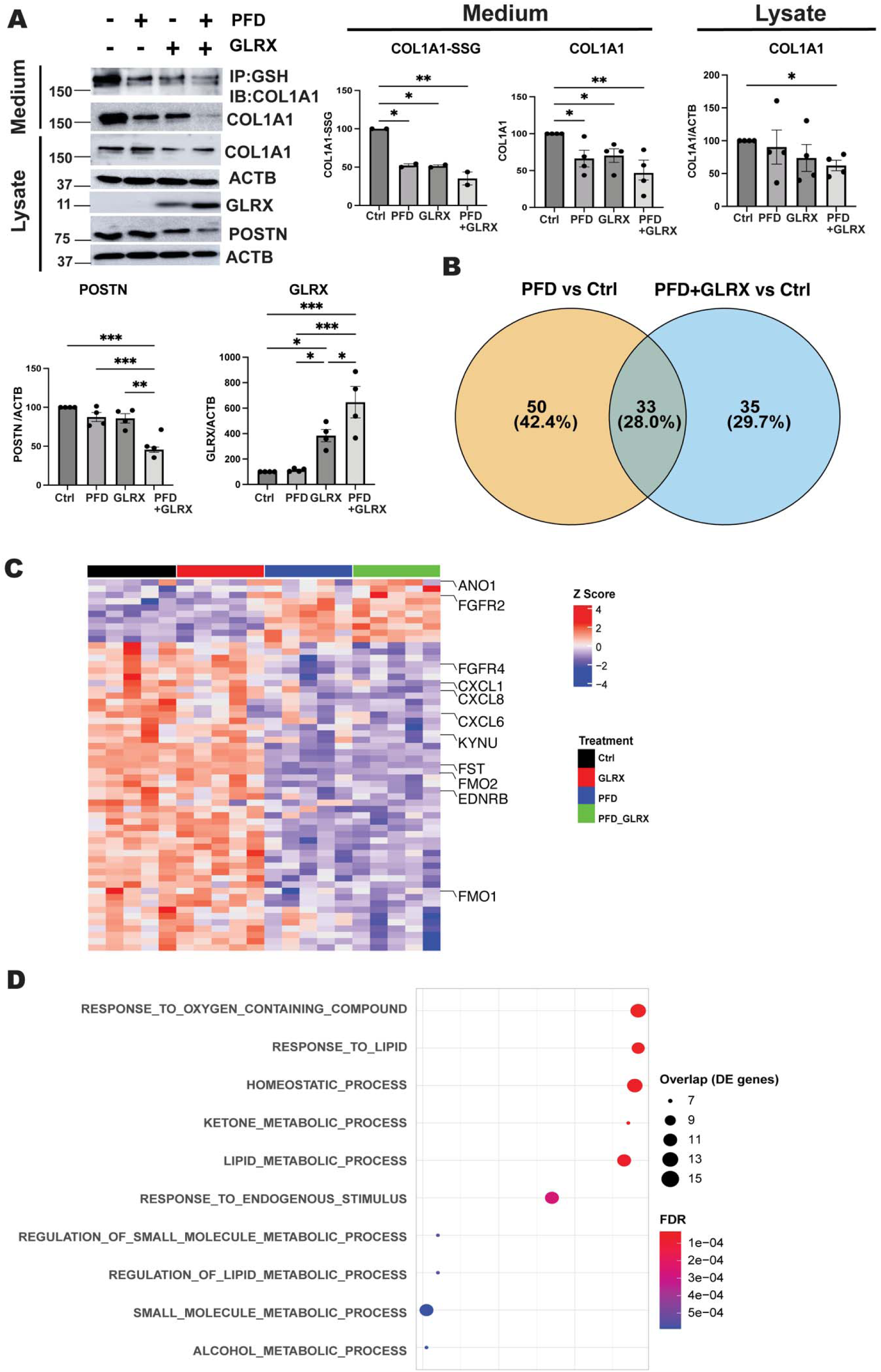
Assessment of the anti-fibroticactivity of GLR X and/ or pirfenido ne in lung fibro blasts from IPF patients. **A)** Impact of pirfenido ne (PFD), GLRX individually or their combination on IPF-derived lung fibroblasts on COL1A1, COL1A1-SSG and POSTN in the conditioned medium and cell lysates. IPF-LF were plated in the presence of GLRX (20 μg/ml). 24 hrs later, cells were switched to serum-free DMEM/F12 for 24 hrs prior to treatment with vehicle or PFD (2 mM) for an additional 2 days. Right and Bottom: Quantification of Western Blots (n= 2-4) using ImageJ software. Blots from cell lysates were normalized to ACTB. **B)** Venn diagram of differentially expressed genes in IPF-LF (n = 5) obtained via bulk RNA sequencing after PFD only or PFD + GLRX. **C, D)** Heatmap (C) and Gene Ontology Biological Process analysis (D) highlighting the 68 differentially expressed genes in the PFD+GLRX treatment group, colored in blue in panel B. z-scores are calculated across samples. Western Blot quantification was performed using ImageJ software. *P<0.05 and **P<0.005 ***P<0.0005 (One-way ANOVA with Tukey’s multiple comparisons test)

### GLRX ameliorates collagen deposition in human precision-cut lung slices and augments pirfenidone’s action

To validate these observations, we next employed the ex vivo platform of PCLS to evaluate the antifibrotic actions of GLRX and combinatorial actions of GLRX plus PFD. We used freshly created PCLS derived from donors without a history of lung fibrosis or patients with IPF. Non-diseased PCLS were treated first with a profibrotic cocktail (FC) or vehicle control (CC) on Day 2 as previously described (33, 34). PFD, GLRX, or their combination were added to the FC-treated slices on Day 4 and maintained for 72 hours (Fig. E4A). No significant change in tissue viability occurred over this culture period (Fig. E4B). A significant decrease in COL1A1 was detected in the conditioned medium from slices treated with GLRX alone or GLRX plus PFD (Fig. E4C). In contrast, the catalytically inactive GLRX C23S did not decrease COL1A1 in the conditioned medium (Fig. E4C), consistent with its previously shown lack of anti-fibrotic activity in mice (15).

A significant decrease in COL1A1 immunoreactivity was apparent in FC-treated lung slices that received GLRX alone or GLRX plus PFD, whereas PFD alone did not affect COL1A1 immunoreactivity (Fig. E4D). Immunofluorescence of CTHRC1 also showed a significant decrease after treatment with GLRX or GLRX plus PFD (Fig. E4E). We next addressed the impact of GLRX and PFD in PCLS from 4 IPF patients (Fig. 7A). Viability over the duration of the exposure regimen was not adversely affected (Fig. 7B). In IPF-derived PCLS, GLRX plus PFD decreased COL1A1 in conditioned medium (Fig. 7C), coinciding with decreases in COL1A1 immunoreactivity in the tissue (Fig. 7D). Concomitant with decreases in COL1A1, GLRX or GLRX plus PFD also decreased CTHRC1 and ACTA2 immunoreactivity (Fig. 7E and 7F). Areas with enhanced GLRX immunoreactivity exhibited significantly attenuated ACTA2 immunoreactivity (Fig. 7G). As expected, treatment with GLRX decreased protein glutathionylation in the PCLS cultures (Fig. 7H). Taken together, these findings indicate that reduction of glutathione-modified proteins by GLRX elicits potent antifibrotic activity in IPF PCLS cultures and that GLRX augments PFD’s antifibrotic action.

**Fig. 7:**
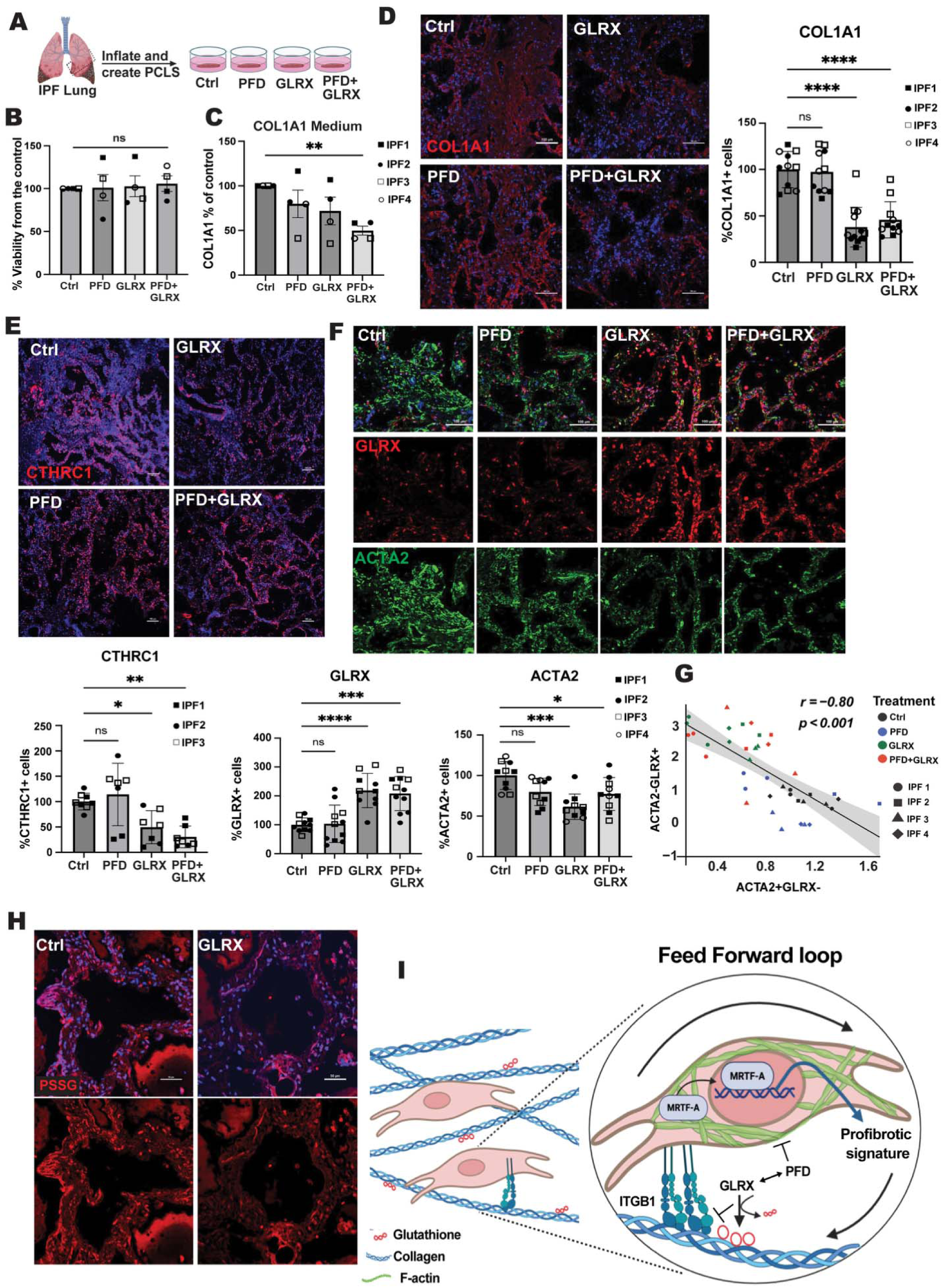
GLR X ameliora tes coll age n deposition in precision-cut lung slices from IPF patients. **A)** Layout of the experimental design. PCLS received PFD (500 μM) and/or GLRX (5μg/ml) administered twice every 72 hours. Slices were harvested 6 days post-treatment. **B)** Viability assessment via Alamar Blue of IPF-PCLS tissues at day 6. Values are normalized to the vehicle (Ctrl) group. **C)** Western blot analysis of COL1A1 in the conditioned medium at day 6 using ImageJ software. Analyses reflect pooled technical replicates obtained from 2 different slices per condition (n = 4). Representative images of COL1A1 **(D)** and CTHRC1 **(E)** and GLRX (red) and ACTA2 (green) **(F)** immunostaining. **G)** Pearson correlation analysis between ACTA2^+^:GLRX^-^ and ACTA2^-^:GLRX^+^ cells in the different treatment groups: data represent results 2-3 technical replicates from 4 different patients. **H)** Total glutathione-modified protein (PSSG) staining in IPF PCLS treated with vehicle or GLRX. Scale bar: 100µm for panels (D-F) and 50μm for panel (H). Images represent 4 different donors. Images were obtained at 20X magnification, and a minimum of 2-3 fields/patient were selected for quantification. Values were normalized to the corresponding untreated control and are presented as a percentage of control across each patient. Raw images were used for HALO software quantification. \**P*<0.05, \*\**P*<0.005, \*\*\*\**P*<0.0001 (One-way ANOVA with Tukey’s multiple comparisons test). Images were linearly scaled (LUT) across all groups; no gamma adjustments were applied. No pseudo-coloring was used. **I)** Graphical abstract that summarizes the findings of this study. Modification of COL1 with glutathione results in disturbed fibril organization and resistance to collagenase degradation. Subsequent activation of ITGB1 and MRTF-A augments expression of ECM and matrix cross-linking genes (18) to create a feed-forward activation pathway that sustains fibroblast activation and deposition of a disordered ECM. Glutaredoxin, by removing glutathione from COL1, breaks through this cycle and results in improved degradability of COL1, dampens fibroblast activation, and ECM deposition. Also depicted is the cooperativity between GLRX and PFD. Illustration made in BioRender.

## DISCUSSION

It has been known for over 30 years that the redox rheostat involving glutathione is disrupted in IPF (9, 10, 35) and aging lungs (36, 37). Nonetheless, attempts to correct this imbalance using NAC to augment glutathione did not result in substantial clinical benefit for patients (8, 10, 11). Multiple possible biochemical scenarios explain the lack of effect of NAC. First, the concentration of NAC achieved locally may have been insufficient to normalize the glutathione redox homeostasis (10). More plausibly, disruptions in glutathione redox homeostasis in the fibrotic lung extend well beyond disruptions of the reduced/oxidized glutathione redox couple (GSH/GSSG) per se, given the ability of glutathione to react with and post-translationally modify proteins (15, 38). In fact, we show herein that NAC fails to efficiently reverse glutathione-modification of a model protein, in contrast to GLRX, the most potent protein deglutathionylating enzyme described to date. Comparative assessment of GLRX and NAC on TGFB1-stimulated fibroblasts reveals a log-fold increased potency of GLRX to decrease COL1 secretion, compared to NAC, pointing to a unique mechanism of action of GLRX.

The ECM of fibrotic lungs displays altered organization, aberrant crosslinking and increased stiffness. Oxidative processes contribute to ECM modifications in IPF. Lysyl oxidases (LOXL) are the main enzyme class inducing crosslinking of collagens and elastin, and their expression is increased in IPF (39, 40). Findings from this study add COL1-SSG to the spectrum of ECM modifications reported in IPF and indicate that this modification is sufficient to alter collagen architecture and biophysics, leading to fibroblast activation. Our recent observations that COL1-SSG activates mechanosensing pathways and induces ECM and matrix crosslinking genes in fibroblasts (18), corroborate earlier findings that ECM disruptions promote fibroblast activation and create a feed-forward loop contributing to fibrosis progression (41, 42). It is exciting to report herein that the GSH conjugation of collagen in IPF lungs can be rectified by GLRX with the potential to interrupt this amplification loop, halting the fibrotic process (Fig. 7I). Notably, our findings herein that GLRX promotes COL1A1 degradability in IPF lung tissues and dampens the activation of mechanosensing pathways point to the potential utility of GLRX as an anti-fibrotic agent in association with its effects on the ECM.

The observation that glutathione-modification of COL1 is sufficient to cause resistance to collagenase degradation (18) is notable. These findings warrant further study into the exact sites of collagen modification by glutathione, an endeavour that was beyond the scope of the present study. The exact (extra)cellular compartment(s) wherein glutathione modification of COL1 occurs also requires further study. We recently reported in TGFB1-stimulated lung fibroblasts that COL1 glutathione modification occurs in the ER, linked to the oxidative folding process of collagen (18). However, glutathione is also abundantly present in the extracellular environment of the lung (9), where oxidative crosslinking of collagen by LOXL enzymes occurs (38). The prior demonstration that extracellular antioxidants interact with collagen, presumably to protect collagen from oxidation (reviewed in (40)), points to the ECM as a potential location of COL1-GSH modification. Besides COL1, fibronectin was recently shown to be glutathione-modified at a cryptic cysteine, leading to the activation of mechanosensing pathways (43), while our previous work showed that di-tyrosine crosslinking of fibronectin caused protease resistance (44). Our focus on COL1 herein is well-warranted given that COL1 is the most highly upregulated ECM protein in IPF lungs. Nonetheless, future studies are needed to unravel glutathione modification of other ECM components and their contribution to the disorganized and pathogenic matrix that accompanies IPF.

A seminal finding in our present study is the discovery of cooperativity between the anti-fibrotic actions of GLRX and pirfenidone in the lung. We previously showed that GLRX activity is diminished in IPF lungs (15). The demonstration herein that combined treatment of GLRX and pirfenidone elicits augmented anti-fibrotic activity compared to either agent alone warrants further clinical studies to assess the combinatorial effects of GLRX and pirfenidone in patients with IPF. Our findings are in line with a prior study in liver fibrosis where GLRX and pirfenidone induce anti-fibrotic effects, and it was demonstrated that GLRX is required for pirfenidone’s anti-fibrotic action (16, 17). The latter study showed that pirfenidone upregulated the *Glrx* gene in a STAT5-dependent manner and that GLRX reversed glutathione modification of SMAD3, thereby dampening activation of the pro-fibrotic TGFB1-SMAD3 pathway (17). The extent to which cooperativity of GLRX and pirfenidone requires reversal of glutathione modification of SMAD3 to dampen TGFB1 signaling in lung fibroblasts or lung tissues will require additional investigation. Consistent with this putative scenario, conditional ablation of *Glrx* from airway basal cells resulted in spontaneous TGFB1 pathway activation (45). The prior demonstration of GLRX’s antifibrotic activity in the liver also warrants further study to address whether removal of GSH from COL1 was one of GLRX’s targets of anti-fibrotic action in the liver.

In aggregate, the findings presented here point to a contributory role of glutathione-dependent protein oxidation to ECM disruptions in IPF. We clearly showed that NAC lacks deglutathionylating activity in contrast to GLRX, the most potent deglutathionylase known to date, demonstrating that GLRX is uniquely different in its mechanism of action from NAC. Our findings identify that GLRX enhances collagen degradability, reduces collagen accumulation, and dampens pathological fibroblast activation and mechanotransduction in IPF-derived fibroblasts, lung tissue, and precision-cut lung slices. All together, along with the demonstrated cooperativity between GLRX and pirfenidone, our findings provide an attractive platform for the clinical development of GLRX as biologic and first-in-class approach aimed at normalizing ECM homeostasis and degradability in IPF.

## MATERIALS AND METHODS

### Reagents and antibodies

The following primary antibodies were used: Collagen Alpha-1(I) Chain Carboxy-Telopeptide antibody (ENH018-FP; Kerafast; Boston, MA); alpha-SMA (ACTA2, 1:5000; A2547; Sigma); beta-actin (ACTB, 1:5000; A5441; Sigma), Periostin (POSTN, 1:1000; ab152099; Abcam), Collagen Triple Helix Repeat Containing 1 (CTHRC1, 1:1000, 16534-1-AP; Proteintech), Integrin a11 (ITGa11, 1:1000, MAB4235-SP, R&D Systems), Integrin B1 activated, clone HUTS-4, (ITGB1, 1:1000, MAB2079Z, EMD Millipore), Focal adhesion Kinase (FAK, 1:1000; 3283T; Cell Signaling; Danvers MA); p-Focal adhesion Kinase (pFAK, 1:1000; 8556T; Cell Signaling), SRC (1:1000; 2011S; Cell Signaling); pSRC (1:1000; 2110S; Cell Signaling), myocardin-related transcription factor-A (MKL1/MRTF-A, 1:1000, Cell Signaling #77098S), F-ACTIN (ab205, Abcam), Glutathione (anti-GSH, 1:1000; Virogen; 101-A-500).

### Fibroblast cultures

Human lung fibroblasts were isolated from non-diseased (NHLF) or IPF (IPF-LF) diagnosed donor lungs of individuals from the University of Michigan and Gift of Life, Michigan, (Michigan IRB: HUM00105694, UVM IRB:STUDY00001544). Fibroblasts were grown in DMEM/F12 (11-330-032; Thermo Fisher Scientific; Waltham, MA) supplemented with 10%FBS and 1% Penicillin-Streptomycin (10,000 U/mL) and 0.05% amphotericin B. The culture medium was supplemented with 50 µg/mL 2-phospho-L-ascorbic acid (49752; Sigma) freshly added at the time of plating to allow deposition of collagen, except in Fig. 2C-E and E2B-F. All experiments were done on fibroblasts between passages 3-7. For all experiments, cells were treated with recombinant GLRX at the time of plating. In selected experiments, the media was supplemented with N-Acetyl-L-cysteine (NAC, Sigma-Aldrich, A9165) at the time of plating at concentrations mentioned in the Fig. legend. Cells received active transforming growth factor beta-1, 24 hours after plating (TGFB1, 0.5 ng/ml, 240-B; R and D Systems; Minneapolis, MN) for 48 hours. For studies treated with PFD, cells were switched to serum-free DMEM/F12 medium for 24 hours before receiving Pirfenidone (PFD, 0-2mM. Selleck Chemicals, S2907) and incubated with PFD for an additional 48 hours. For studies involving GFOGER peptide, the cells were switched to serum-free DMEM/F12 medium one day prior to addition of the peptide and incubated for an additional 24 hours in the same starvation medium with the GFOGER peptide (3-D Life GFOGER-3 Peptide, 10ug/ml, Cellendes, P21-3).

### Collagen glutathionylation and turbidity measurements

Collagen modification was performed following a previously published protocol (18). Rat tail type I collagen (COL1; 354236, Corning, NY) was diluted to 3.5 mg/ml with 10× PBS and water, and the pH was adjusted to 7.5 with sodium hydroxide. The solution was incubated with 5 mM oxidized glutathione (GSSG; G6654, Sigma) for 15-30 min at room temperature. For gel preparation, approximately 100 µL of COL1 or modified-COL1 solution was added per well in 4-well chamber glass slides (or equivalent surface area) and incubated at 37 °C for at least 2 h to allow polymerization. The resulting COL1 gels were washed once with PBS before fibroblast seeding. For turbidity kinetic analysis, the pH of all collagen solutions was carefully adjusted to 7.4 before pipetting into clear-bottom 96-well plates. Absorbance at 313 nm was read every minute for 90 min using a preheated Microplate Spectrophotometer (Agilent, USA) at 37◦C. Glutathionylation of human COL1 (HuCOL1) using GSH-Biotin was performed as follows: 500 µg/ul HuCOL1 was incubated with 3 mM GSH-Biotin in the presence of 280 μM glucose (Glc) (Milipore, G8769) and 10 mU glucose oxidase (GOx) (Sigma Aldrich, G7141-10KU) at room temperature. Samples were run on a 10% SDS–PAGE gel under non-reducing conditions and subjected to western blotting for Streptavidin; total collagen was assessed using Coomassie stain. To detect the effect of GLRX on collagenase degradability, the 500ug/ml COL1 was subjected to recombinant GLRX (35ug/ml) with 1 mM Nicotinamide Adenine Dinucleotide Phosphate (NADPH), 35 µg/ml glutathione reductase (GR), 0.2 mM reduced glutathione (GSH) for 2 hours, following an established protocol (28). 10U/mL Clostridium collagenase (C8176; Sigma) was then added to collagen and incubated for 16 hours. Reactions were stopped by the addition of Laemmli sample buffer. Samples were subjected to 7.5% SDS-PAGE and detection of collagen degradation patterns via Coomassie Blue staining (18).

### Assessment of collagen degradation in human lung tissues

Lung samples from 6 IPF patients were obtained from The University of Vermont Medical Center, following rapid autopsy, using IRB-approved protocol (CHRMS18-0583). The tissues were crushed under liquid nitrogen and homogenized in a buffer containing 100 mM Tris HCL pH 7.5, 1mM EDTA, and 1:100 protease/phosphatase inhibitor (Thermo Fisher Scientific, 78444). The homogenates were subjected to a freeze-thaw cycle at -80°C then spun down at 10,000g for 10 min and the supernatant was collected. Protein concentration was estimated using a Bio-Rad Detergent-Compatible Protein Assay (Bio-Rad, Hercules, CA), and 350 µg of protein was incubated for 2 hours at 37°C with 1 mM NADPH, 35 µg/ml GR, 0.2 mM GSH, and 35 µg/ml recombinant catalytically active GLRX C26S, synthesized as previously described (28). Finally, the samples were incubated with 30 μg of bacterial collagenase I (J13820.MC) for 16 hours at 37°C. Collagenase activity was terminated by incubation on ice, and COL1A1 was detected by Western blotting.

### Assessment of collagen glutathione modification in human lung fibroblasts

Fibroblasts were lysed in ice-cold buffer containing 20 mM Tris, 150 mM NaCl, 1% [v/v] Nonidet P-40, 1% [v/v] protease and phosphatase inhibitor cocktail for Western blot analysis. To detect COL1A1 glutathionylation, samples were lysed in modified buffer (50 mM Tris, 150 mM NaCl, 1% Nonidet P-40, 5 mM EDTA, 0.1% SDS, 0.5% sodium deoxycholate, 1% protease and phosphatase inhibitor cocktail, and 20 mM N-Ethylmaleimide (NEM). The cell lysates were freeze-thawed, centrifuged at 15,000g for 15 min supernatant was collected. Protein concentration was determined using the DC Protein Assay kit (Bio-Rad, 500012). For immunoprecipitation, 300-350 µg protein was incubated overnight at 4 °C with 3 µl anti-GSH antibody and subsequently pulled down with Dynabeads Protein G (Invitrogen, 10-004-D). Samples were resolved on SDS-PAGE gel and followed by blotting for COL1A1. For negative controls, indicated samples were pretreated with 50 mM DTT for 1-2 hours at 4 °C to reduce glutathionylation. Excess DTT was then removed using Bio-Spin 6 columns (Bio-Rad), and the flow-through was collected and subjected to immunoprecipitation and Western blotting as described above using anti-GSH antibody and COL1A1, respectively. Digital images of Western blots were acquired using the Amersham Imager 600 system (GE Healthcare, Chicago, IL) and quantified using ImageJ software version 2.14.0/1.54f. Results were normalized to ACTB or GAPDH.

### Human precision cut lung slices (hPCLS)

Lung tissue from subjects with IPF (n=4) was obtained from explanted lungs of individuals undergoing transplant. All subjects provided informed consent and were approved by the University of Michigan IRB (HUM00105694). Control non-fibrotic lungs were obtained from donors deemed not suitable for transplant and were provided by Gift of Life, Michigan. Use of biospecimens was approved by the University of Vermont IRB (CHRMS18-0583, STUDY00001544) (n=3). Lungs were shipped overnight and kept at 4 °C and sectioned within 24 hours. Briefly, the right upper or lower lobes were inflated by injecting 3-4% warm low-melting agarose prepared in serum-free (SF) DMEM/F12 media. Slices were cut with a vibratome (Compresstome VF-510-0Z) to a diameter of 1 cm and a thickness of 450-500 μm. Media was changed 6 hours after slicing. The next day, the hPCLS isolated from non-diseased donors were stimulated first with DMEM/F12 containing 0.1% FBS, 1% Pen/Strep, and a profibrotic cocktail (FC) or control cocktail (CC). The FC was prepared with 5 ng/ml recombinant transforming growth factor-β (TGF-β) (240-B-010/CF, R&D Systems), 10 ng/ml platelet-derived growth factor-AB (PDGF-AB) (PHG0134, GIBCO), 10 ng/ml tumor necrosis factor-α (TNF-α) (410-MT-010/CF, R&D Systems), and 5 μM lysophosphatidic acid (LPA) (62215, Cayman Chemical) using previously described protocols (33, 34). Treatment with PFD and/or GLRX started at day 4, and slices were harvested at day 6. For PCLS from IPF patients, slices were treated with PFD or GLRX individually or in combination for 6 days, at concentrations indicated in the Fig. Legends.

The PFD treatment regimen was identical to a prior study (34). Tissue viability was assessed using Alamar blue (DAL1025, Thermofisher) at days 1 and 6. Conditioned medium was pooled from 2 different slices for each condition and stored at − 80 °C for collagen assessment. Slices were fixed with 4% paraformaldehyde (PFA) for 30 min and subsequently washed twice with DPBS and embedded in paraffin.

### Immunofluorescence Analysis

Fibroblasts were fixed in 4% paraformaldehyde (PFA) for 10-15 minutes at room temperature, followed by 2 washes in phosphate-buffered saline (PBS) at room temperature. For PCLS, 5 μm sections were incubated in Tris-EDTA (pH 9.0) for antigen retrieval at 95°C for 10–20 minutes. Non-specific binding was blocked using 10% normal goat serum for 1 hour at room temperature. Primary antibodies were diluted in blocking solution and incubated overnight at 4°C in a humidified chamber. After three PBS washes, appropriate fluorophore-conjugated secondary antibodies were applied for 1 hour at room temperature in the dark. Nuclei were counterstained with DAPI (1 µg/ml) for 15 minutes. Sections were mounted using Aqua-poly/Mount mounting medium. Images were acquired using a Nikon A1R point scanning confocal laser inverted microscope. Images were acquired using both 10X (Plan Apo λ 10X, objective numerical aperture 0.45) and 20X (Plan Apo λ 20X, objective numerical aperture 0.75) objectives. DAPI excitation was done using a 402.5 nm diode laser. Alexa Fluor 645 (Goat anti-Rabbit IgG (H+L) Cross-Adsorbed Secondary Antibody, Alexa Fluor™ 647 -A-21244) was used for MRTF-A, COL1A1, CTHRC1, ITGB1, and GLRX and excitation was done using a 647 nm diode laser. Alexa Fluor 488 (Goat anti-Mouse IgG (H+L) Highly Cross-Adsorbed Secondary Antibody, Alexa Fluor™ 488 -A-11029) was used for ITGB1, ITGA11, and ACTA2, and excitation was done using a 487.6 nm diode laser. The images were captured in sequential scan mode. NIS-Elements AR V5.21 (Nikon) software was used. Images were linearly scaled (LUT) across all groups; no gamma adjustments were applied. No pseudo-coloring was used. Images represent 3-4 different donors, and a minimum of 2-3 fields/patient were acquired. Raw images were used for quantification with HALO software (v4.1.5944) using the cell-by-cell mode (HighPlex: Indica Labs -HighPlex FL v5.2.2). Quantification was performed on the entire field images with no selective regions, and the total percentage of positive cells was calculated and used for statistical analysis. PSSG staining was performed as previously described (46). Briefly, paraffin-embedded tissue sections were deparaffinized and rehydrated through graded series of alcohols. Free thiols were blocked using N-ethylmaleimide (NEM; Thermo Fisher Scientific). A GLRX-based derivatization reaction was carried out by incubating the tissue with a reaction mix containing GLRX-C26S, GR, GSH, NADPH, ethylenediamine tetraacetic acid (EDTA), and Tris-HCl buffer for 1 hour at room temperature. The newly exposed thiols were then labeled with 1 mM 3-(N-maleimido-propionyl) biocytin (MPB #10008879, Cayman Chemicals). Sections were incubated with a streptavidin-conjugated fluorophore (Streptavidin, Alexa Fluor™ 555 Conjugate, Thermofisher, S32355) and followed by nuclei counterstaining with DAPI (1 µg/ml) for 15 minutes. Sections were mounted using Aqua-poly/Mount mounting medium. Excitation was done using a 561.4 nm diode laser. Imaging was done using a Nikon A1R point scanning confocal laser inverted microscope using the 10X (Plan Apo λ 10X, objective numerical aperture 0.45) objective.

### RNA sequencing and Gene expression

Total RNA was extracted from cell lysates using the RNeasy Mini Kit (74106; Qiagen, Valencia, CA). RNA-Seq libraries were built with the SMARTer Stranded Total RNA-Seq Kit v2 (Cat. 634413, Takara Bio USA). Library quality was assessed by Bioanalyzer using a DNA HS chip (Agilent) and quantified by Qubit (Thermo Fisher Scientific). Libraries were single-end sequenced (Single End 75 BP) and sequenced on a HiSeq-1500 instrument. Subsequent FASTQ files were aligned using Hisat2. Library counts were normalized using the Trimmed Means of M method and batch corrected using COMBATseq before performing differential gene expression. Differential expression analysis was conducted using the DESeq function (47), with the Wald test specified for hypothesis testing. This function fits a generalized linear model (GLM) for each gene, using the negative binomial distribution to account for overdispersion in count data. This analysis identifies genes with statistically significant differences in expression between the treatment groups using log2FC |1| and padj < 0.05. In DESeq2, the reported p-value reflects the significance of differential expression for each gene tested individually, while the adjusted p-value (padj) accounts for multiple hypothesis testing across all genes using false discovery rate (FDR) correction. Because RNA-seq analyses involve testing thousands of genes simultaneously, relying on raw p-values would lead to an inflated number of false positives. Therefore, genes are considered differentially expressed based on the adjusted p-value (commonly padj < 0.05), which controls the expected proportion of false discoveries among the set of significant genes. All the analyses were conducted using the R programming language version 4.5.2. FASTQ files and raw counts matrix were uploaded in the National Center for Biotechnology Information (NCBI) Sequence Read Archive (SRA) under BioProject accession PRJNA1430049.

### GLRX Activity Assay

Activity of GLRX and N-acetylcysteine (NAC) was measured using diE-GSSG (Cayman Chemical) conjugated to bovine serum albumin (BSA) according to previous reports (28). BSA (Sigma-Aldrich) was reduced with 1 mM DTT (Sigma-Aldrich) for 30 min at room temperature and passed through an Amicon Ultra 10 kDa centrifugal filter unit (Millipore) to remove excess DTT. diE-GSSG (0.3 mM) was incubated with reduced BSA (0.1 mM) at room temperature for 1 hr (E-GS-BSA). Excess diE-GSSG was removed from the E-GS-BSA through Amicon Ultra 30 kDa centrifugal filter units and subjected to dialysis (D-Tube Dialyzer Mini MWCO, Millipore) against 0.1 M potassium phosphate buffer (pH 7.5). The protein concentration of resolved E-GS-BSA was determined using the DC Protein Assay Kit (Bio-Rad) before measuring GLRX activity. NAC (Sigma-Aldrich) was dissolved in deionized H2O (1 mM). Increasing concentrations of WT GLRX and NAC were loaded onto a 96-well plate (Thermo Scientific) (48). Following a similar approach to E-GS-BSA, 500ug/ml of HuCOL1 (Vitro COL1, Advanced Biomatrix) was incubated with 0.1mM of diE-GSSG or vehicle at room temperature for 30 minutes, followed by removal of the excess diE-GSSG as mentioned earlier. The resulting modified HuCOL1 was incubated with a 5 ng/well final concentration of recombinant GLRX. Fluorescence was read at excitation 525 and emission 545 at 1 min intervals for 30-60 min using an Agilent plate reader.

### Second Harmonic Imaging Microscopy (SHIM)

200 µL of the prepared rat tail (RT) COL1 or RT COLSSG gels was plated in MatTek slides and left to polymerize at 37 °C for 24 hours. During imaging, 0.1 M phosphate-buffered saline (PBS) was added. A Zeiss LSM7 inverted microscope (Carl Zeiss AG, Oberkochen, Germany) was used for imaging, which is equipped with an Achroplan 20x/0.8 objective lens. All samples were imaged using identical acquisition parameters: 800 nm A Chameleon XR pulsed Ti: sapphire laser (Coherent, Santa Clara, CA, USA) excitation range between 45-70% power, NDD detector gain 600-700, 16-bit depth, 0.59 µm pixel size over a 606.7 × 606.7 µm field of view. Z-stacks were acquired at 5 µm intervals over 20 planes (95 µm total depth) (49). Due to the heterogeneity in collagen densities between gel replicas across different days, laser settings were adjusted per paired experiment (RTCOL1/RTCOL1-SSG) to prevent saturation and clipping of the brightest intensities. For collagen fiber image extraction (filament analysis), a threshold was applied to each imaging stack to demarcate collagen fibers from background. The threshold was chosen by ramping up the cutoff intensity until background shot noise reached an average size <= 10 pixels. Due to the high reproducibility of SH imaging, the same threshold was applied to every experiment (25K [38%], 16bit). A particle filter was applied (<= 10 pixels, 3.5µm^2^), and the remaining thresholded structures were saved as slice-based coordinate objects (X, Y, Intensity, Z position). The Z-axis continuity of collagen fibers using 5µm z-step sampling was insufficient to perform 3D measurements, and image stacks were processed as a series of 2D slices. The area of filaments in the FOV was calculated (µm^2^ or %FOV) per slice throughout the stack (Fig. E1A). An efficient method to quantify clustering of fibers involves calculating the area of filaments within a discrete radial search area (Discrete Density). The radius of the search area matched the approximate average length of individual collagen fibers (20µm). The search area was applied to every filament coordinate in each slice of the image stack, and the area of filaments within the search area was quantified and expressed as %SA (percentage of search area). Histograms of discrete density values were used to illustrate the amount and proportion of fibers that had clustered together into aggregates (50). In separate experiments, high-resolution Z-step acquisitions (512 × 512 pixels, zoom 1.5, 0.554 µm/pixel, 283 × 283 µm field, 0.67 µm z-step) preserved collagen fiber continuity between slices, allowing clusters to be iso-surfaced and reconstructed into 3D objects. Reconstructed objects used only those clusters that had an average discrete density of >= 5% MSA (> than ∼2 overlapping fibers).

### Statistical Analyses

All analyses were performed using GraphPad Prism software (Version 10.5.0) by ANOVA using the Tukey post-hoc test for multiple comparisons. Pairwise comparisons were analyzed by Student’s t-test. Except for RNA sequencing, all experiments were repeated 3 times. Data from one representative experiment are represented as mean ± S.E.M. For all analyses, P values ≤ 0.05 were considered significant.

## Acknowledgments

We thank Dr. Zea Borok, Department of Medicine, University of California, San Diego for helpful discussions and Dr. Princess Rodriguez at University of Vermont Bioinformatics Shared Resource for support with computational analysis (PRID:SCR_027493). This work is the result of NIH funding, in whole or in part, and is subject to the NIH Public Access Policy. Through acceptance of this federal funding, the NIH has been given a right to make the work publicly available in PubMed Central

## Author contributions

YJH and HA contributed to the overall conception and design. HA, MT, MN, RA, JBTD, EMC, MM, TB, DB, MH, and SBC conducted and analysed experiments. GH conducted the SHIM image analysis. DJT oversaw image analysis and quantification. DJT, KJB, JSH, VJT, SKH, ADV, and VA provided conceptual contributions and key reagents. HA and YJH wrote the manuscript and created Figures. All authors provided editorial comments and approved the final draft.

## Data, code, and materials availability

Bulk RNA sequencing data generated during this study are available in the National Center for Biotechnology Information (NCBI) Sequence Read Archive (SRA) under BioProject accession PRJNA1430049.

## Ethics Statement

The University of Vermont Institutional Review Board Committee on Human Research in Medical Sciences and the University of Michigan IRB granted approval for these studies (CHRMS18-0583, STUDY00001544, HUM00105694).

## Online Data Supplement

**Figure E1:**
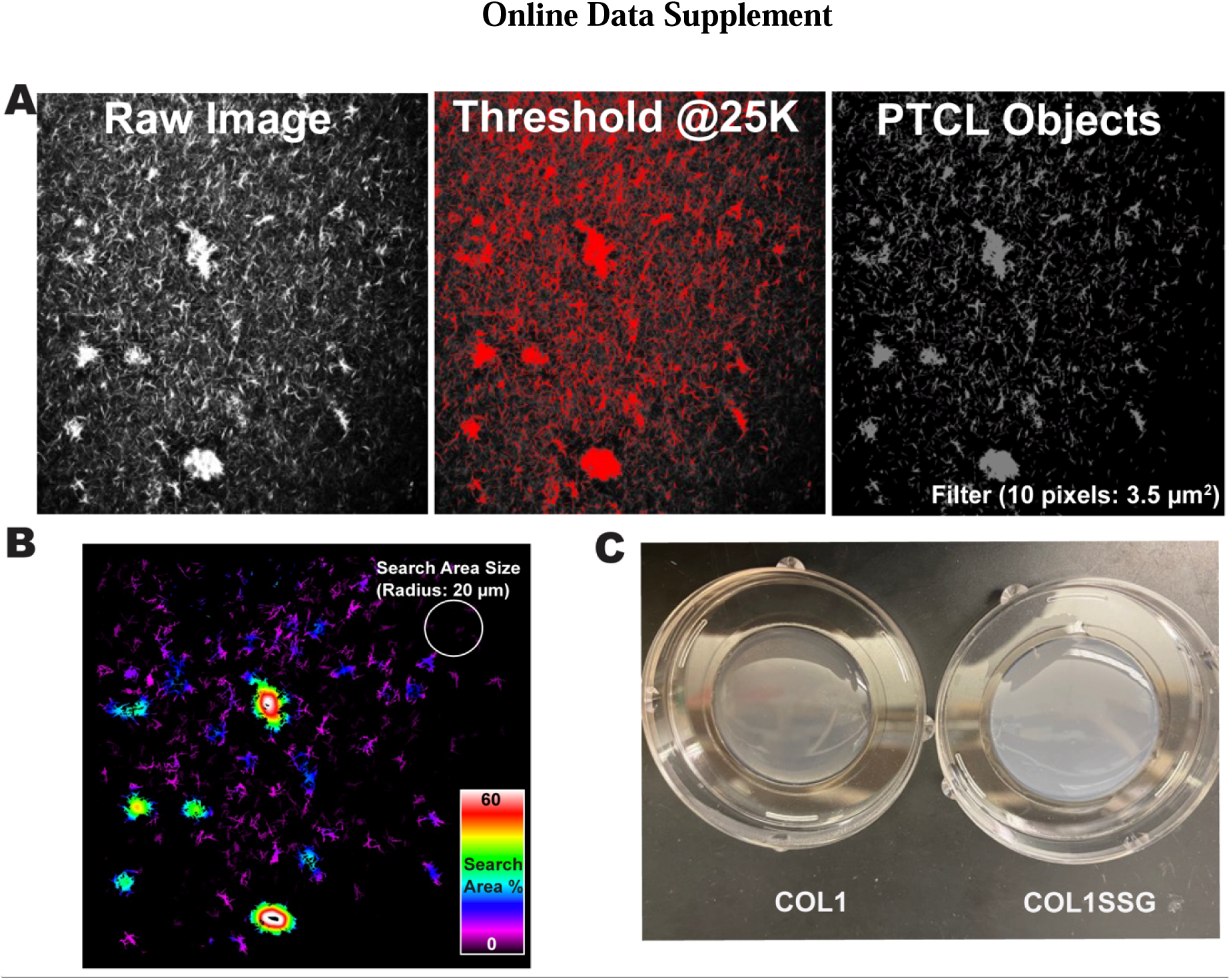
Analysis of COL1 and COL1-SSG through SHG image processing and cluster quantification. **A)** Fiber extraction workflow applied to each slice: raw SHIM image, threshold at 25K (red), and particle-filtered objects (PTCL) after removing structures of 10 pixels (3.5 µm²) or smaller. **B)** Discrete density map of segmented fibers in a representative COL1-SSG slice. Each fiber pixel is color-coded by the percentage of its 20 µm radial search area (insert circle) occupied by other segmented fibers (0–60%). **C)** Visual appearance of unmodified COL1 and COL1-SSG after complete polymerization.

**Figure E2:**
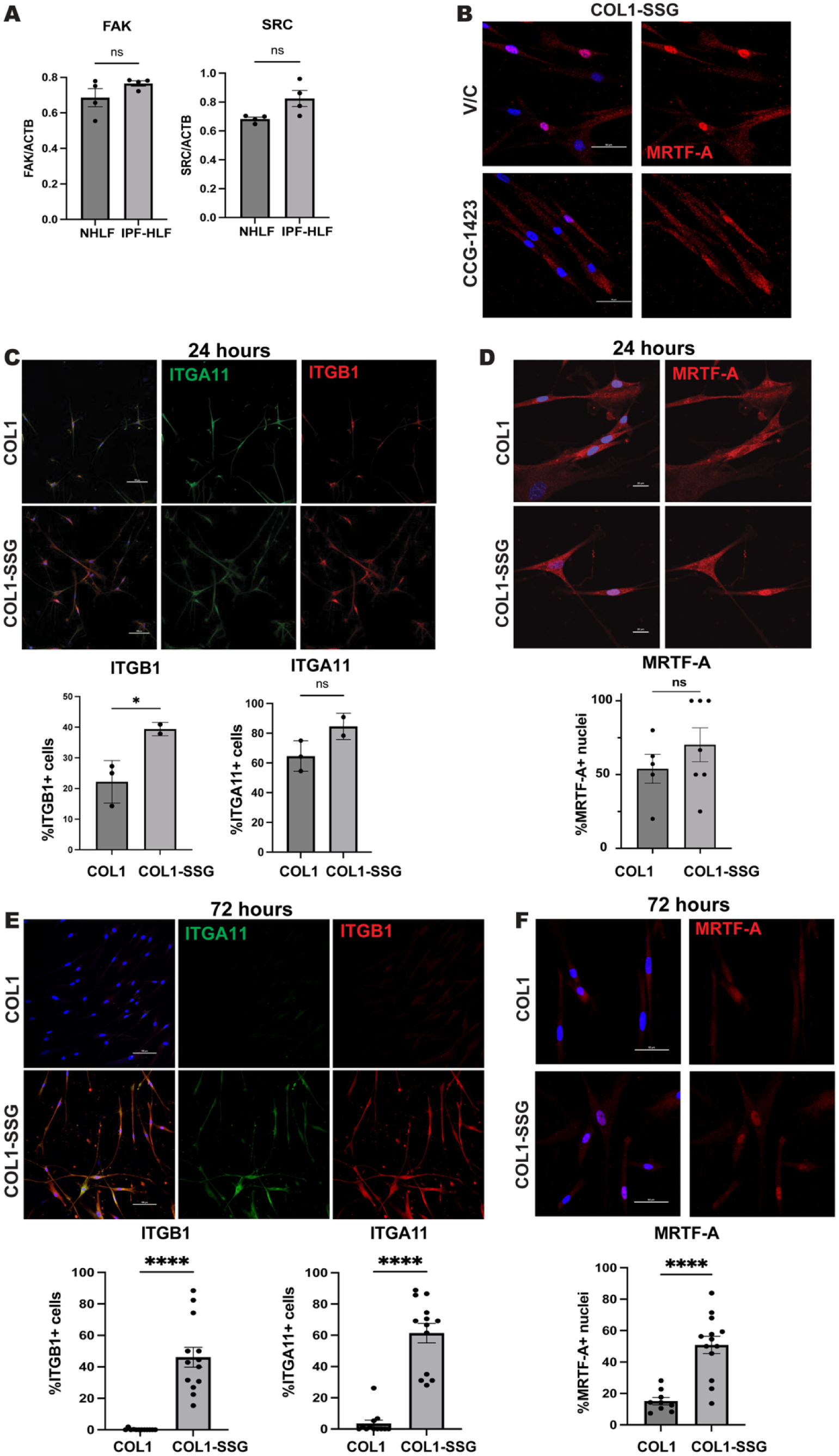
Mechanosensing activation in NHLF via integrinβ1 signaling after plating on RTCOL1-SSG. **A)** Western blot quantification for the total FAK and SRC in NHLF and IPF-LF from Figure 2B. **B)** Representative images of MRTF-A after CCG-1423 treatment in IPF-LF plated on rat tail COL1-SSG. Scale bar = 50 µm. Results from 1 out of 3 representative experiments. **C)** Representative images of Integrin A11 and B1 immunostaining of NHLF plated on COL1 versus COL-SSG after 24 hours (n=3). Bottom: Quantification of % ITGB1^+^ and ITGA11^+^ cells. Scale bar = 100 um. **D)** Representative images of MRTF-A immunostaining of NHLF plated on COL1 versus COL-SSG (n=3). Bottom: Quantification of % nuclear MFTF-A positive cells. Scale bar = 20 µm. **E)** Representative images of Integrin A11 and B1 immunostaining of NHLF plated on COL1 versus COL-SSG and assessment 72 hours later (n=3). Scale bar = 100 µm. Bottom: Quantification of % ITGB1^+^ and ITGA11^+^ cells. **F)** Representative images of MRTF-A immunostaining of NHLF plated on COL1 versus COL-SSG and analysis 72 hours later (n=3). Right: Quantification of % nuclear MFTF-A positive cells. Scale bar = 50 µm. **C-F)** Results from 1 out of 3 representative experiments are shown with at least 3-5 fields quantified per condition. Image quantification was performed using HALO software on 3 different NHLF. \**P*<0.05, \*\*\*\**P*<0.0001 (Student’s t-test). Graphs are represented as mean ± SEM.

**Figure E3:**
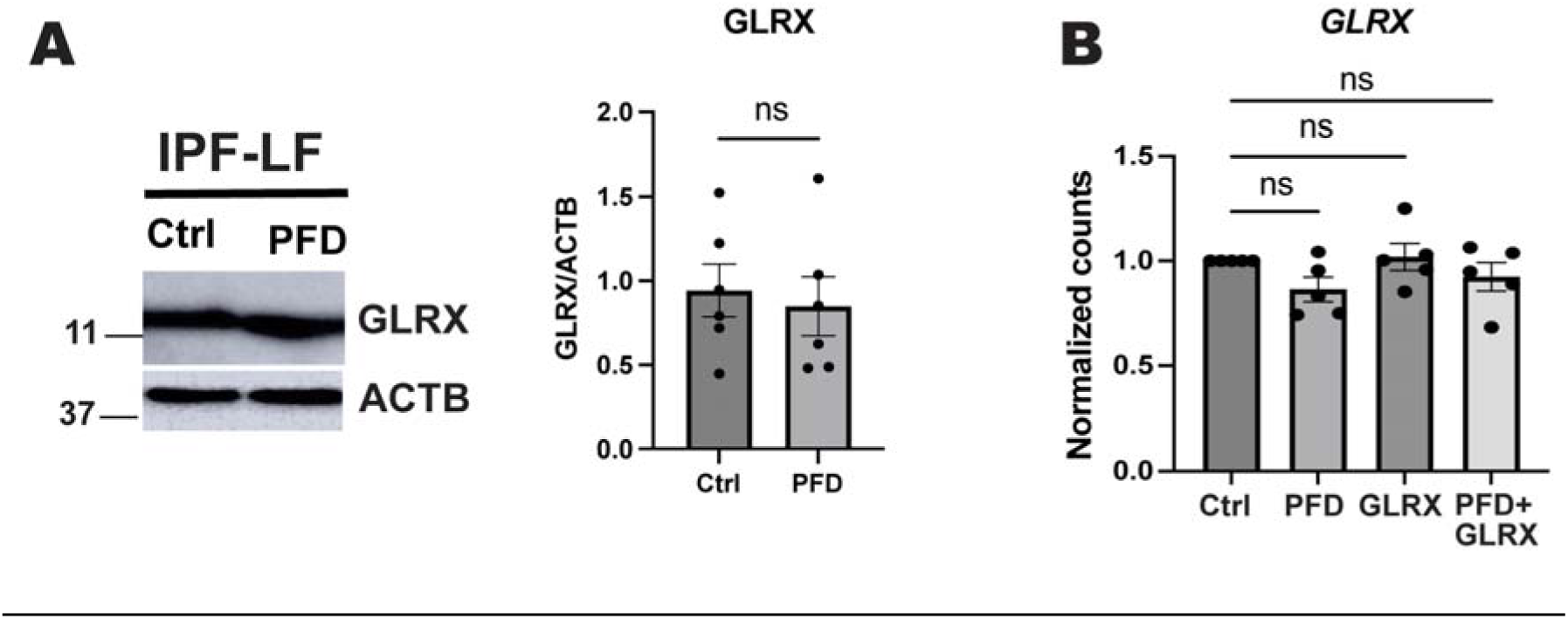
Lack of effect of pirfenidone on GLRX levels. **A)** Western blot analysis for GLRX in IPF-LF after receiving 2 mM PFD for 48 hours (n=6). Right: Quantification of Western Blots using ImageJ software. Blots were normalized to ACTB. **B)** *GLRX* mRNA expression in IPF lung fibroblasts after different treatments determined by bulk RNA sequencing. Transcripts per million (TPM) for each patient were expressed relative to that patient’s Ctrl value, set to 1. Each data point represents fibroblasts from one patient; data are mean ± SEM, n = 5 patients; ns, not significant by repeated-measures one-way ANOVA with Dunnett’s multiple comparisons test.

**Figure E4:**
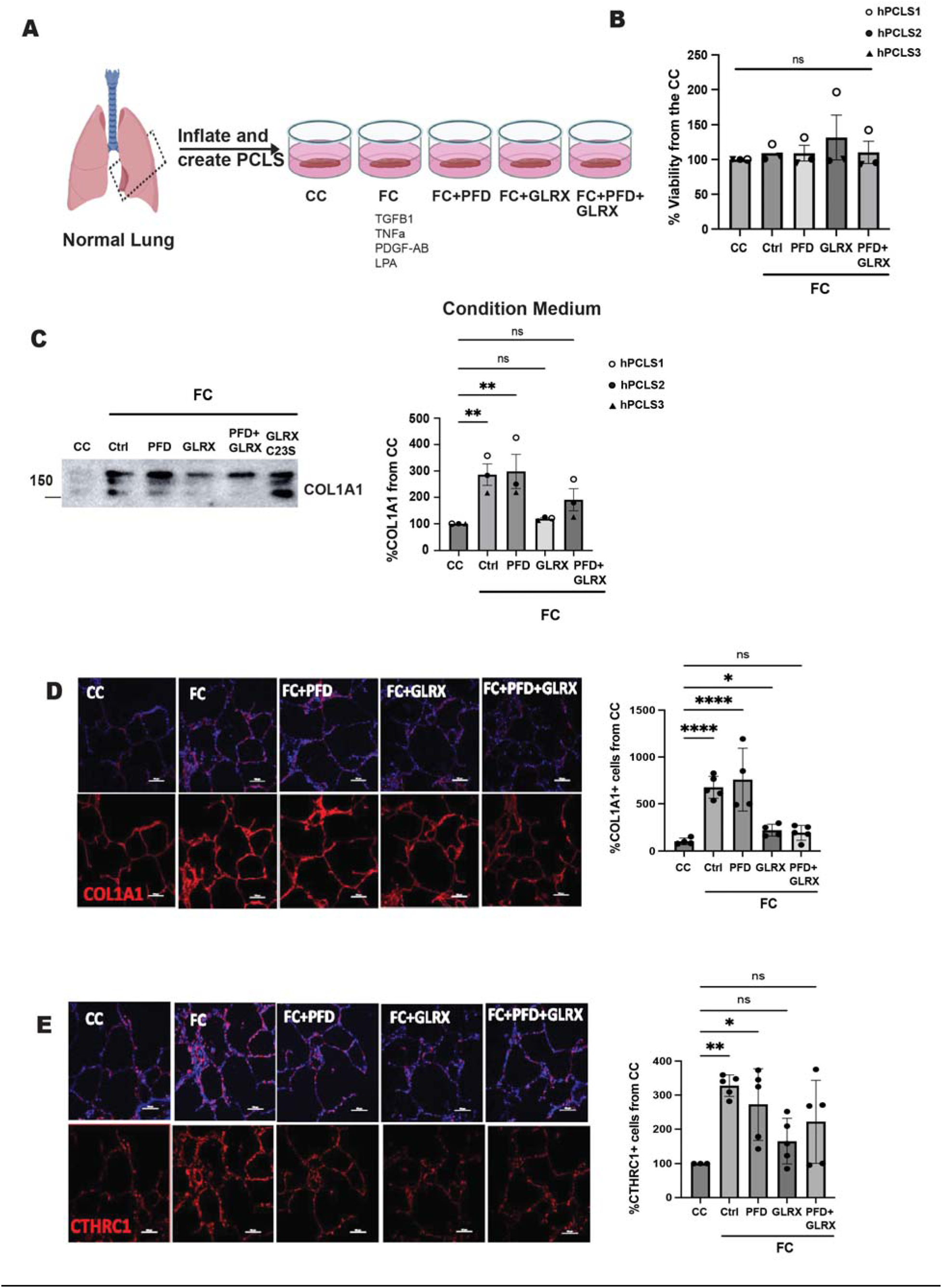
GLRX attenuates collagen deposition in non-diseased human precision-cut lung slices treated with pro-fibrotic cocktail. **A)** Layout of the experimental design. **B)** Viability assessment via Alamar Blue of Normal PCLS tissues at day 6. Values are normalized to the group receiving vehicle control (CC) at day 6. **C)** Assessment of COL1A1 in the conditioned medium at day 6 (Western Blot Analysis). Blot shown is from one representative donor. Right: Quantification of COL1A1 in conditioned medium from 3 different donors. Blots were quantified via ImageJ. **D, E)** Representative images of COL1A1 (D) and CTHRC1 (E) immunostaining in the indicated treatment groups. Images represent 1 of the 3 different donors. Right: Quantification of COL1A1 or CTHRC1 immunofluorescence. (n = 3) Scale bar = 100 μm. Tissue slices received PFD (500 μM) and GLRX (5μg/ml) on day 4 post-treatment with the pro-fibrotic cocktail. \**P*<0.05, **P<0.005 and \*\*\*\**P*<0.0001 (one-way ANOVA).

